# Mammalian oocytes matured under simulated microgravity retain developmental competence

**DOI:** 10.64898/2026.12.15.774100

**Authors:** Tomohiro Kohama, Go Nagamatsu

## Abstract

Recent advances in space exploration technologies have heightened interest in the potential for mammals to reproduce and thrive in space. Although microgravity is hypothesized to influence mammalian reproduction, its specific effects on oocyte maturation remain unclear. This study explored the impact of simulated microgravity (SMG), generated by a two-axis clinostat, on mouse and bovine oocyte maturation. In mice, the maturation rate was comparable between the SMG and 1G groups; however, SMG-matured oocytes exhibited enlarged first polar bodies and expanded perivitelline space. The fertilization rate was higher in the SMG group (SMG: 61.0%, 1G: 43.3%), whereas progression to the two-cell and blastocyst stages was consistent across both groups. Blastocysts derived from SMG-matured oocytes had fewer cells, but trophectoderm/inner cell mass (TE/ICM) differentiation and live birth rate were comparable between the two groups. Additionally, SMG-matured bovine oocytes retained developmental competence. These findings indicate that mammalian oocytes matured under SMG sustain the ability to develop into viable offspring.

## Introduction

On Earth, gravity acts as a persistent physical force that significantly influences biological processes such as cell differentiation and the development of tissues and organs [1]. In contrast, the microgravity environment encountered in space can lead to alterations in cellular behavior and the development of various tissues [2, 3]. Understanding the impact of microgravity on mammalian reproduction is crucial for evaluating the potential to sustain reproductive capabilities during long-term space habitation.

The ovary is a fundamental organ for female fertility [4]. In mammals, oocytes within the ovary are initially arrested at prophase I of meiosis and are enveloped by granulosa cells to form follicles [5]. Within these follicles, oocytes grow through interactions with granulosa cells and are eventually ovulated as mature eggs [6]. As oocytes transition to mature eggs, they resume meiosis and progress to metaphase of the second meiotic division, thus gaining the ability to be fertilized [7]. This oocyte maturation process encompasses crucial events, such as chromosomal segregation and spindle formation, which are essential for the next generation [8, 9]. With advancements in assisted reproductive technologies, oocyte maturation can be reproduced *in vitro* as *in vitro* maturation (IVM) [10, 11]. The effects of IVM on oocytes under microgravity conditions have garnered increasing interest.

Simulated microgravity (SMG) systems, such as rotating bioreactors and clinostats, are widely used to investigate the biological effects of microgravity on Earth [12–14]. Previous studies have explored the impact of SMG on the culture of follicles isolated from mouse ovaries [15, 16], demonstrating that SMG impairs follicular survival and oocyte quality by altering the granulosa cell organization and inducing ultrastructural abnormalities in oocytes. In contrast, *in vitro* fertilization under SMG has successfully produced fertilized embryos that developed into live offspring [17]. Although these findings suggest that SMG affects both follicle growth and embryonic development, the specific effects of SMG on oocyte maturation remain unclear. IVM under SMG conditions induces abnormalities in oocyte maturation, including spindle defects [18] [19]. However, it is unclear whether these structures affect the potential of oocytes to develop into live offspring. Additionally, prior research has predominantly used mouse models, with the effects of SMG on oocytes from species other than mice remaining largely unexplored.

This study explored the effects of SMG on mammalian oocyte maturation using mouse and bovine models. Mouse cumulus–oocyte complexes (COCs) were subjected to IVM under 1G or SMG, and evaluated for maturation rate, oocyte morphology, fertilization competence, and offspring production. Additionally, bovine oocytes were examined to evaluate the feasibility of obtaining fertilizable oocytes under SMG in different mammalian species. These findings provide novel insights into the effects of SMG on mammalian oocyte maturation and developmental competence, advancing our understanding of reproductive potential in space-like environments.

## Materials and Methods

### Animals

Female BDF1 mice (C57BL/6N females crossed with DBA/2 males) purchased from Japan SLC (Hamamatsu, Japan) were used to prepare COCs. Female ICR mice (Japan SLC) were used as ET recipients in this study. All animals were housed and maintained in accordance with national and institutional regulations and guidelines. All experimental procedures complied with the Guide for the Care and Use of Laboratory Animals and were approved by the Institutional Committee of Laboratory Animal Experimentation of the University of Yamanashi (A5-8).

### Collection of COCs from mouse ovaries

Ovaries were collected from 3-week-old BDF1 mice 48 h post-intraperitoneal injection with 5 IU equine chorionic gonadotropin (eCG). Ovaries were transferred to prewarmed handling medium composed of Leibovitz’s L-15 medium (Merck, Darmstadt, Germany) supplemented with 5 % (v/v) fetal bovine serum (FBS; SIGMA, Waltham MA, USA) and 10 U/mL penicillin, 10 µg/mL streptomycin (Fujifilm, Osaka, Japan) to remove excess surrounding tissues using 26G needles (Terumo, Tokyo, Japan). Under a dissection microscope (MZ8; Leica, Wetzlar, Germany), ovaries were punctured with a 26G needle, and COCs containing oocytes >80 µm in diameter and surrounded by at least two layers of cumulus cells were collected and subjected to IVM.

### Collection of COCs from bovine ovaries

Bovine ovaries were obtained from a local abattoir and transported to the laboratory in phosphate-buffered saline (PBS: Fujifilm). COCs were collected from antral follicles measuring 2 to 3 mm in diameter on the ovarian surface by aspirating follicular contents using a 10-mL syringe (Terumo) fitted with an 18G needle (Terumo). The aspirated follicular contents were transferred to culture dishes containing BO-WASH medium (Astec, Fukuoka, Japan), and COCs surrounded by more than three layers of cumulus cells were selected for IVM.

### IVM of mouse oocytes

COCs collected from mouse ovaries were transferred to microtubes (0.6 ml tube; Thermo Fisher Scientific, Massachusetts, USA) containing IVM medium: αMEM (Thermo Fisher Scientific, Massachusetts, USA) supplemented with 5 % (v/v) FBS, 0.1 IU/mL FSH, 1.2 IU/mL human CG (hCG; Gonatropin, ASKA Pharmaceutical, Tokyo, Japan), and 4 ng/mL epidermal growth factor (EGF; Fujifilm). The medium was preincubated overnight in a 5 % CO₂ incubator to equilibrate the CO₂ concentration [20]. IVM was then performed at 37 °C in 5 % CO_2_ and 95 % air for 16 h. Following IVM, oocytes were denuded and assessed for meiotic maturation, defined as progression to metaphase II (MII) with extrusion of the first polar body.

To generate SMG, a two-axis clinostat (Zeromo; Kitagawa, Hiroshima, Japan) was used to rotate samples at 5.5 rpm around the x-axis and 6.5 rpm around the y-axis to counteract gravitational forces. IVM was performed under SMG to evaluate the effects of microgravity on oocyte maturation (SMG group). As a control, IVM was conducted under normal gravity (1G group).

### IVM of bovine oocytes

COCs collected from the ovaries were transferred into microtubes containing IVM medium (BO-IVM; Astec, Fukuoka, Japan) that had been preincubated overnight in a 5 % CO₂ incubator to equilibrate the CO₂ concentration. IVM was performed at 38.5 °C in 5 % CO_2_ and 95 % air for 24 h. To evaluate the effects of altered gravity on oocyte maturation, IVM was performed under SMG or 1G conditions.

### IVF, IVC, and ET of mouse oocytes

IVF, IVC, and ET were performed as previously described [21]. Briefly, spermatozoa were collected from 10– to 20-week-old BDF1 males through epididymal puncture, placed in TYH medium (LSI Medience, Tokyo, Japan), and preincubated at 37 °C in 5 % CO_2_ and 95 % air for 1.5 h to allow capacitation. IVF was performed by adding 1×10^5^ sperm to the TYH drops containing mature oocytes. Six hours post-IVF, fertilized oocytes with two pronuclei (2 PN) were washed and cultured in KSOM medium (Merck). Two-cell embryo formation was assessed 24 h post-IVF, and blastocyst development was evaluated on day 4 of IVC. A subset of two-cell stage embryos was transferred into the oviducts of pseudopregnant ICR females at 0.5 days post-coitus (dpc). The offspring were delivered via cesarean section at 18.5 dpc.

### IVF and IVC of bovine oocytes

Frozen semen used for IVF was sourced from a local abattoir and thawed in a pre-warmed BO-Semen Prep medium (Astec). For fertilization, 10–15 mature oocytes were co-incubated with 2 × 10⁶ spermatozoa in 100 μL of BO-IVF medium (Astec) at 38.5 °C in 5 % CO_2_ and 95 % air for 6 h. Post-IVF, the oocytes were washed and cultured in BO-IVC medium (Astec). The development of four- to eight-cell embryos was assessed 48 h post-IVF, and blastocyst development was evaluated on days 8 of IVC.

### Spindle assembly analysis

Mature oocytes were fixed in 4 % paraformaldehyde (PFA) for 30 min, followed by blocking with Blocking One Histo (Nacalai Tesque, Kyoto, Japan) at room temperature for 30 min. The oocytes were subsequently incubated overnight at 4 °C with a monoclonal mouse anti-α –tubulin antibody (1:500 dilution, Merck). Alexa Fluor 488-labeled goat anti-mouse IgG (1:500 dilution; Thermo Fisher Scientific) was used as the secondary antibody. DNA was counterstained with DAPI (Nacalai Tesque, Kyoto, Japan), and imaging was performed with an LSM 900 confocal microscope (ZEISS, Oberkochen, Germany).

### Analysis of ICM and TE in blastocysts

Blastocysts were fixed in 4 % PFA for 30 min, followed by blocking with Blocking One Histo (Nacalai Tesque) at room temperature for 30 min. Subsequently, blastocysts were incubated overnight at 4 °C with the following primary antibodies: rabbit monoclonal anti-CDX2 antibody (provided by Dr. Hitoshi Niwa, Kumamoto University) and mouse polyclonal anti-Nanog antibody (1:500 dilution; Becton Dickinson, Franklin Lakes, USA). The secondary antibodies used were Alexa Fluor 555-labeled goat anti-mouse IgG and Alexa Fluor 488-labeled donkey anti-rabbit IgG (both 1:500 dilution; Thermo Fisher Scientific). DNA was counterstained with DAPI, and imaging was performed with an LSM 900 confocal microscope (ZEISS) at 2-µm intervals along the z-axis.

### RNA purification and quantification

Total RNA was extracted from blastocysts using NucleoSpin RNA XS (Takara Bio, Kusatsu, Japan) following the manufacturer’s protocol. First-strand cDNA was synthesized from the extracted RNA using ReverTra Ace qPCR Master Mix with gDNA Remover (Toyobo, Osaka, Japan). Quantitative PCR was performed using the Thunderbird Next SYBR qPCR Mix (Toyobo) according to the manufacturer’s instructions. The cycling conditions were as follows: initial denaturation at 95 °C for 30 s, followed by 45 cycles of 95 °C for 5 s and 60 °C for 30 s. Primers targeting caudal-type homeobox 2 (*Cdx2*), Nanog homeobox (*Nanog*), and TATA box-binding protein (*Tbp*) were designed using Primer-BLAST (National Institutes of Health; Table 1) and synthesized by Integrated DNA Technologies (Coralville, IA, USA). Data analysis was performed using the Light Cycler 480 software (Nippon Genetics, Tokyo, Japan). Gene expression levels were normalized to *Tbp*, and relative gene expression was calculated using the (ΔΔCT) method. Results are presented as mean ± standard error (SE) from at least three independent experiments per group.

**Table 1.**
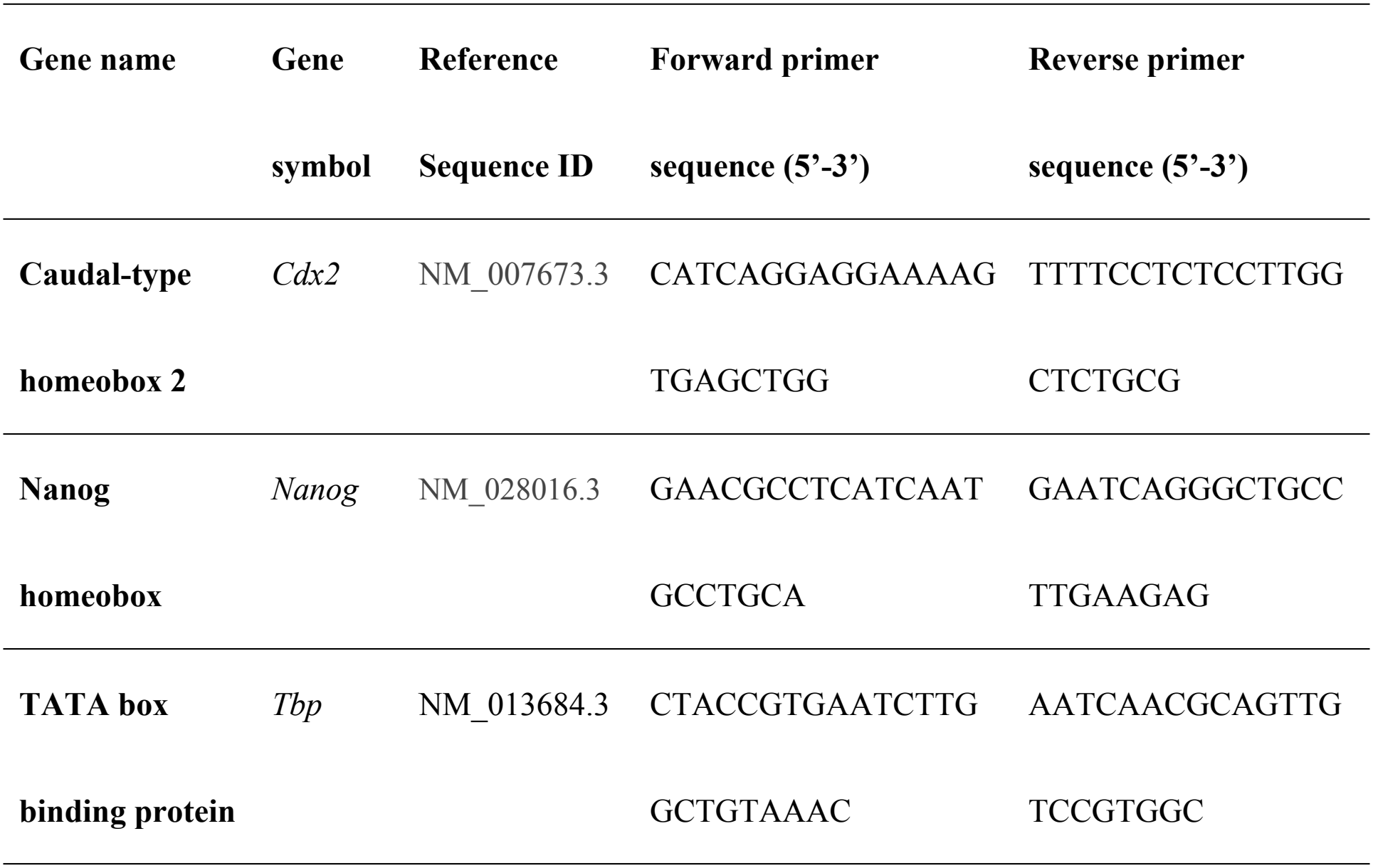
Sequences of the primers for qPCR.

### Statistical analysis

Depending on the experiment, either a two-sample t-test or Wilcoxon rank-sum test was applied following the Shapiro–Wilk normality test. Fisher’s exact test was used to evaluate oocyte maturation, fertilization, embryo development, and live birth rates.

## Results

### SMG-derived mouse oocytes exhibit maturation competence

Mouse oocyte maturation under microgravity was assessed via IVM performed under SMG generated using a two-axis clinostat and standard 1G conditions (Fig 1).

**Fig 1.**
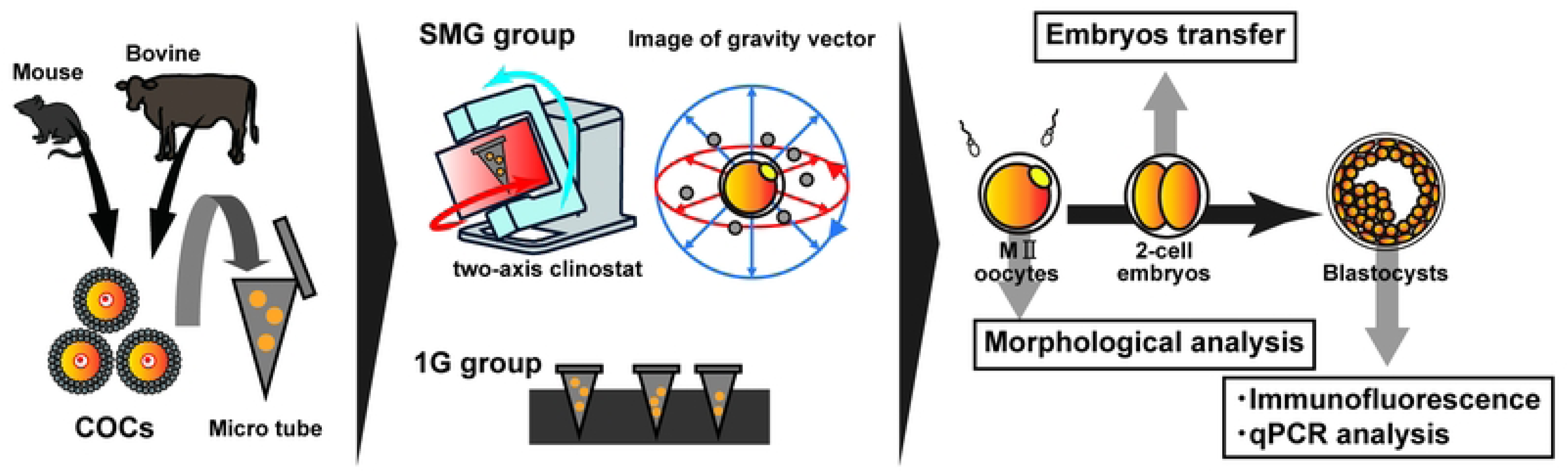
Schematic overview of the study. Cumulus-oocyte complexes (COCs) collected from mouse and bovine ovaries were transferred to microtubes containing *in vitro* maturation (IVM) medium. These microtubes were mounted on a two-axis clinostat and rotated around the x– and y-axes during IVM to disperse the gravitational vector, thereby generating simulated microgravity (SMG). As a control, IVM was performed under normal gravity (1G). Metaphase II (MⅡ) oocytes obtained post-IVM were used for *in vitro* fertilization (IVF) or morphological analysis. Two-cell embryos obtained post-IVF were either used for embryo transfer (ET) or *in vitro* embryo culture (IVC). Blastocysts obtained post-IVC were subjected to immunofluorescence or qPCR analysis.

The proportion of mature oocytes that extruded the first polar body was comparable between the SMG and 1G groups, at 88.8 % and 87.2 %, respectively (Fig 2A) (Supporting information 1). Subsequently, mature oocytes obtained post-IVM were subjected to morphological evaluation. Given that the morphology of the zona pellucida and perivitelline space (PVS) correlates with fertilization competence [22], high-magnification (63×) bright-field images of mature oocytes were acquired, and the zona pellucida thickness and PVS area were quantified (Fig 2B). Zona pellucida thickness was comparable between the SMG and 1G groups (8.13 and 8.10 µm, respectively) (Fig 2C). In contrast, the PVS area was significantly larger in the SMG than in the 1G group (1249.6 and 973.3 µm², respectively) (Fig 2D). The first polar body was significantly larger in the SMG (438.2 µm²) than in the 1G group (394.3 µm²) (Fig 2E). Although the oocyte size was larger in the 1G than in the SMG group (4184.4 and 4247.0 µm², respectively), the difference was not statistically significant (Figu 2F). Immunostaining for α-tubulin in mature oocytes revealed normal spindle formation in both groups (Fig 2G).

**Fig 2.**
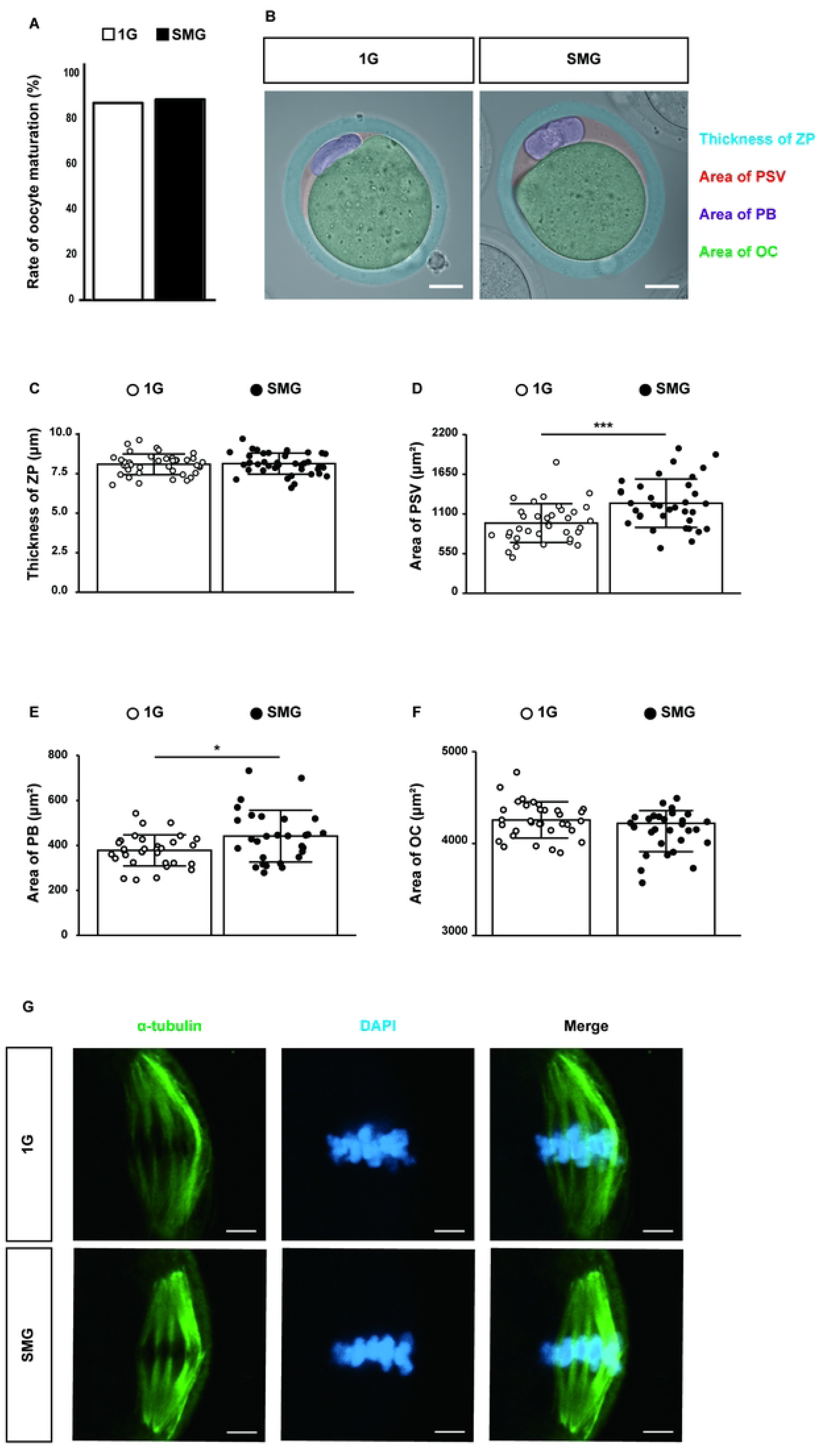
Morphological comparison of metaphase II (MII) oocytes. (A) Maturation rate (MⅡ/cumulus-oocyte complexes (COCs)) post-IVM was comparable between 1G (87.2 %, n = 157/180) and SMG (88.8 %, n = 159/179) groups (*p = 0.746*). (B) Representative morphology of MⅡ oocytes; left panel, 1G; right panel, SMG. Scale bars = 20 µm. (C) Zona pellucida (ZP) thickness was comparable between 1G (8.10 ± 0.65 µm, n = 40) and SMG (8.13 ± 0.66 µm, n = 40) groups (*p = 0.764*). (D) The perivitelline space (PVS) area was significantly larger in SMG (1249.6 ± 330.6 µm², n = 35) than in 1G (973.3 ± 264.9 µm², n = 35) group (*p < 0.001*). (E) The first polar body (PB) area was significantly larger in SMG (438.2 ± 118.8 µm², n = 29) than in 1G (394.3 ± 88.3 µm², n = 33) group (*p = 0.022*). (F) Oocyte (OC) size was larger in SMG (4184.4 ± 252.5 µm², n = 29) than in 1G (4247.0 ± 215.3 µm², n = 33) group (*p = 0.073*). (G) Immunostaining for microtubules and chromosomes with α-tubulin and DAPI, respectively, revealed normal spindle formation in both groups; upper panels, 1G; lower panels, SMG. Scale bars = 2 µm. The bar graphs in (C–F) represent mean values with standard deviation (SD) as error bars; individual data points are indicated by dots. Data are representative of more than three replicates. Statistical analysis was performed using Fisher’s exact test for oocyte maturation rates (A) and the Wilcoxon ank-sum test for (C–F). Asterisks indicate significant differences between the groups (* P<0.05, *** P < 0.001).

These findings indicate that while oocyte maturation rates are comparable under SMG and 1G conditions, SMG induces the extrusion of larger polar bodies and expansion of the PVS without disrupting spindle assembly. The developmental competence of mature oocytes obtained under SMG was evaluated further.

### SMG-derived mouse oocytes exhibit enhanced fertilization rates

To evaluate fertilization competence, mature oocytes derived from the 1G and SMG conditions were cultured with sperm for 6 h (Fig 3A). The fertilization rate was 61.0 % in the SMG group, which was approximately 1.5-fold higher than that in the 1G group (43.3 %) (Fig 3B). In contrast, the developmental progression from fertilized oocytes with two pronuclei (2PN) to the two-cell stage at 24 h of in vitro culture (IVC) was comparable between the SMG and 1G groups (91.8 % and 94.1 %, respectively). Accordingly, the transition from the two-cell stage to blastocyst formation on day 4 of IVC did not differ significantly between the SMG and 1G groups (78.7 % and 84.4 %, respectively) (Fig 3B) (Supporting information 1).

**Fig 3.**
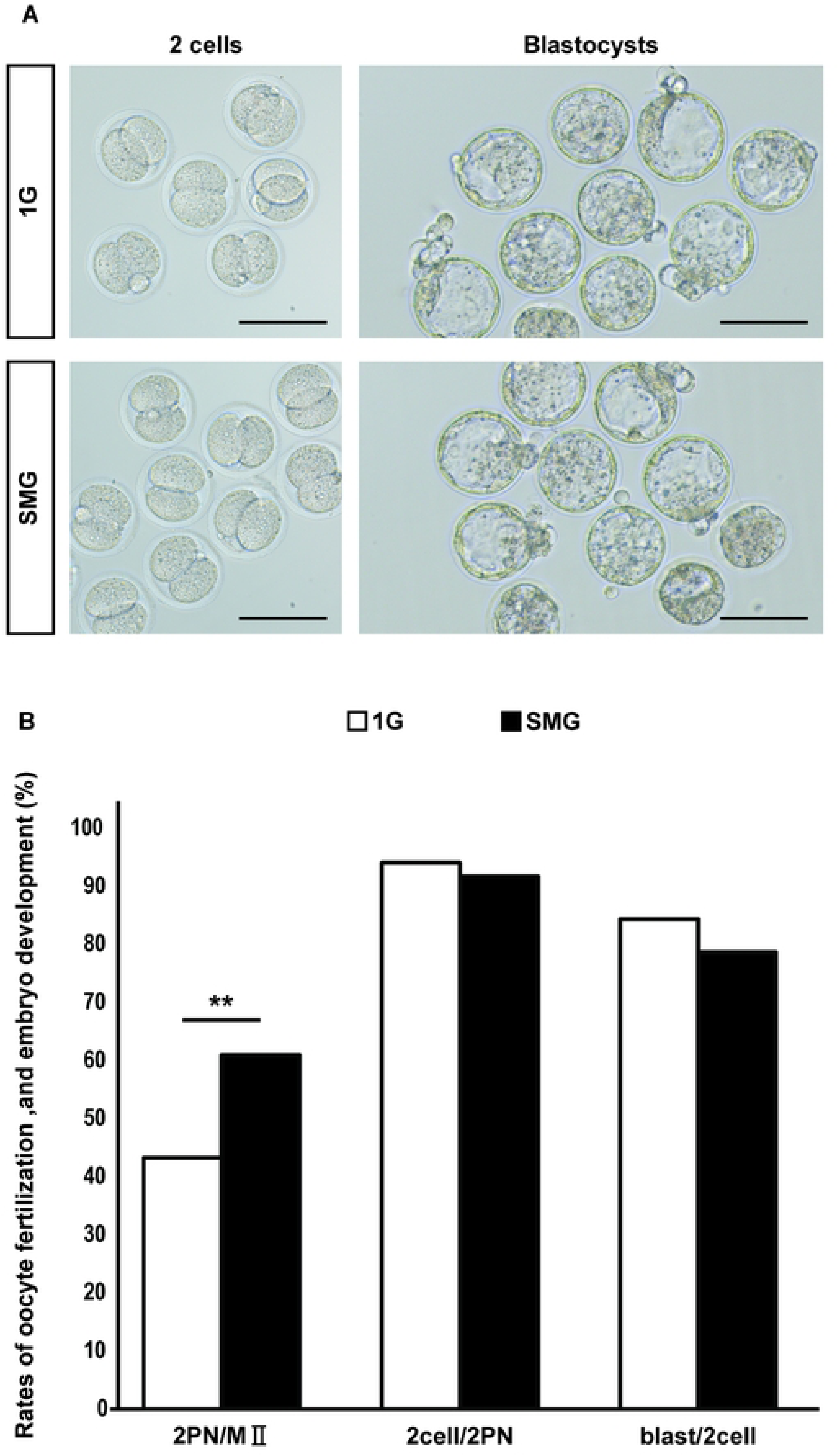
Fertilization and developmental competence of oocyte. (A) Typical morphology of two-cell embryos and blastocysts in the 1G and SMG groups. Scale bars = 100 µm. (B) The fertilization rate post-IVF was significantly higher in SMG (61.0 %, n = 97/159) than in 1G (43.3 %, n = 68/157) group (*p = 0.002*). The developmental rate to the two-cell (2-cell/2 PN) and blastocyst (blastocyst/2-cell) stages post-IVC was comparable between 1G (94.1 %, n = 64/68; 84.4 %, n = 54/64, respectively) and SMG (91.8 %, n = 89/97; 78.7 %, n = 70/89, respectively) groups (*p = 0.763, 0.410,* respectively). Data are representative of more than five replicates. Statistical analyses were performed using Fisher’s exact test. Asterisks indicate significant differences between the groups (** P < 0.01).

These results indicate that IVM under SMG enhances fertilization competence, effectively producing fertilized oocytes without compromising subsequent development to the blastocyst stage. The potential of these embryos to develop into viable offspring was assessed further.

### SMG-derived mouse oocytes produce viable offspring

The quality of embryos derived from SMG-matured oocytes was evaluated by immunofluorescence staining of blastocysts on day 4 post-IVC (Fig 4A). Blastocysts were stained for CDX2 and Nanog, markers of the trophectoderm (TE) and inner cell mass (ICM), indicating higher numbers of CDX2– and Nanog-positive cells in the 1G than in the SMG group (Fig 4B). Total cell number was markedly higher in the 1G than in the SMG group (Fig 4B). Despite these differences, the proportion of CDX2– and Nanog-positive cells within the blastocysts was comparable between the two groups (Fig 4C). qPCR analysis revealed no significant differences in *Nanog* and *Cdx2* mRNA expression levels between the two groups (Fig 4D). These findings suggest that while blastocysts derived from SMG-matured oocytes have reduced total cell number, their differentiation into TE and ICM lineages is maintained.

**Fig 4.**
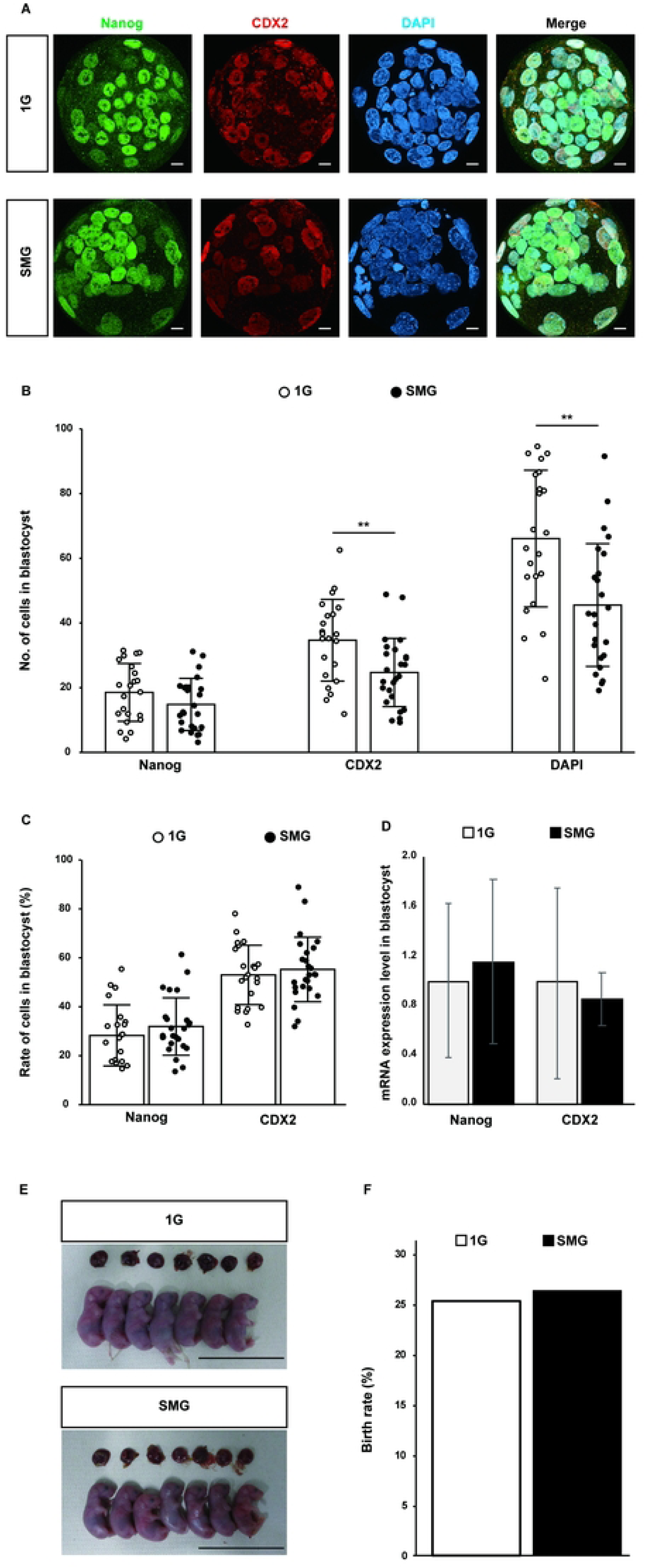
Quality and developmental competence of blastocysts. (A) Representative images depicting inner cell mass (ICM) and trophectoderm (TE) stained with anti-Nanog and anti-Cdx2 antibodies, respectively; upper panels, 1G; lower panels, SMG. Scale bars = 10 µm. (B) Quantification of Nanog-, Cdx2-, and DAPI-positive cells revealed higher cell numbers in 1G (Nanog, 27.8 ± 13.1; Cdx2, 52.0 ± 18.5; DAPI, 99.1 ± 31.0; n = 22) than in SMG (Nanog, 22.1 ± 11.7; Cdx2, 37.0 ± 15.5; DAPI, 68.3 ± 27.9; n = 25) group (*p = 0.143, 0.006, and 0.001,* respectively). (C) The Rate of ICM and TE cells in the blastocyst was comparable between the 1G (Nanog, 28.3 ± 12.2; Cdx2, 53.0 ± 11.9; n = 23) and SMG (Nanog, 31.9 ± 11.5; Cdx2, 55.3 ± 12.9; n = 25) groups (*p = 0.389 and 0.547*, respectively). (D) Relative mRNA expression levels of *Nanog* and *Cdx2* were comparable between 1G and SMG groups (*p = 0.901 and 0.872*, respectively); data were normalized to the 1G group. (E, F) The live pup rate post-embryo transfer (ET) was comparable between 1G (25.3 %, n = 21/83) and SMG (26.3 %, n = 35/133) groups (*p = 1.00*). Scale bars = 1 cm. Bar graphs in (B–D) represent mean values with standard deviation (SD) as error bars; individual data points are indicated by dots. Data are representative of more than three replicates. Statistical analysis was performed using a two-sample t-test for (B–D) and Fisher’s exact test for (F). Asterisks indicate significant differences between the groups (** P < 0.01).

To examine whether SMG-matured oocytes could produce viable offspring, two-cell embryos obtained post-in vitro fertilization (IVF) were transferred to pseudopregnant recipient mice. In the SMG group, 133 two-cell embryos were transferred, resulting in 35 live offspring (26.3 %), which was comparable to the 25.3 % live birth rate in 1G group (21 pups from 83 two-cell embryos) (Fig 4F).

Thus, although blastocysts derived from SMG-matured oocytes were smaller and contained fewer cells post-fertilization than those from 1G-matured oocytes, fertilization competence and potential to produce live offspring remained uncompromised.

### Bovine oocytes matured under SMG retain developmental competence

Considering the future sustenance of mammalian life in microgravity, analogous research on animal species beyond mice is imperative. This study employed bovine ovaries, which share reproductive traits with humans, including the ovulatory cycle and oocyte size [23–25]. To evaluate bovine oocyte maturation under SMG, COCs were subjected to IVM under 1G and SMG conditions (Fig 5A). Post-IVM, COCs exhibiting cumulus expansion were co-cultured with sperm. Post-IVF, development to the 4–8-cell stage occurred in 15.5 % and 19.5 % of oocytes in the 1G and SMG groups, respectively (Fig 5B). Blastocyst formation rates were 43.8 % and 56.3 % in the 1G and SMG groups, respectively (Fig 5B) (Supporting information 1). Blastocyst quality was assessed by quantifying the number of cells following DAPI staining (Fig 5C). Consistent with observations in mouse embryos, the cell number tended to be lower in the SMG group, although the difference was not statistically significant (Fig 5D).

**Fig 5.**
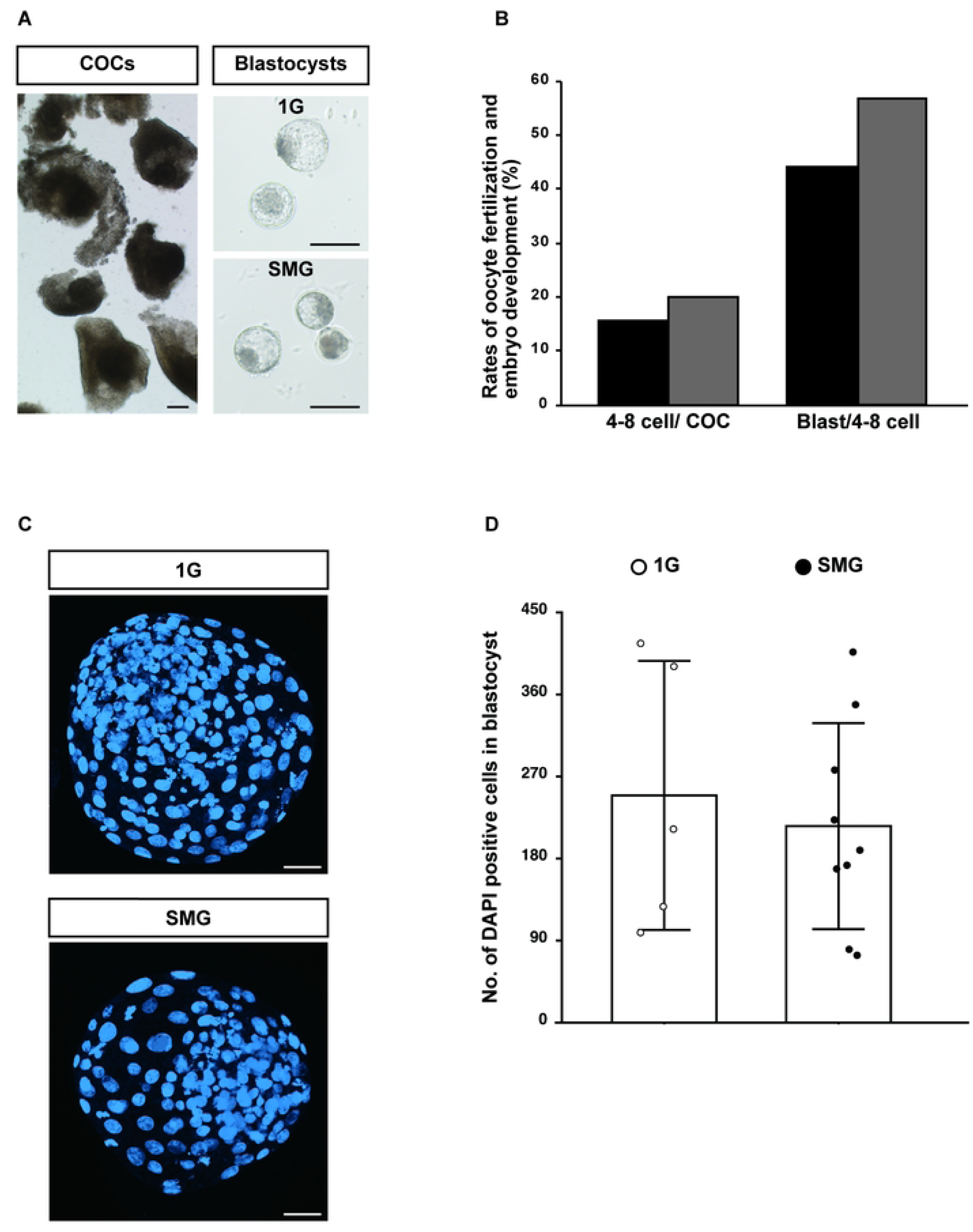
Fertilization and embryonic developmental rates of bovine oocytes. (A) Representative images depicting the morphology of bovine cumulus-oocyte complexes (COCs) and blastocysts from 1G and SMG groups. Scale bars = 200 µm. (B) Fertilization rate post-IVF in 1G, 15.5 % (n = 16/103), and SMG, 19.5 % (n = 16/82) groups (*p =0.558*). Blastocyst developmental rates in 1G, 43.8 % (n = 7/16) and SMG, 56.3 % (n = 9/16) groups (*p = 0.722*). (C) Fluorescence images of bovine blastocysts following DAPI staining. Scale bars = 50 µm. (D) Quantification of DAPI-positive cells in bovine blastocysts in 1G, 249.2 ± 147.5 (n = 5) and SMG, 215.6 ± 113.0 (n = 9) groups (*p = 0.672*). Bar graphs in (B and D) indicate mean values with standard deviation (SD) as error bars; individual data points are indicated by dots. Data are representative of more than three replicates. Statistical analyses were performed using Fisher’s exact test for (B) and Wilcoxon rank-sum test for (D).

Collectively, these findings indicate that bovine oocytes subjected to IVM under SMG retain developmental competence.

## Discussion

In mammals, including mice, primordial germ cells (PGCs) originate during early embryogenesis and migrate to the genital ridges by mid-gestation, where they differentiate into oogonia [26]. These oogonia then enter meiosis and develop into oocytes arrested at prophase of the first meiotic division [27, 28]. Within the ovary, these oocytes resume meiosis, advance to the metaphase stage of the second meiotic division, and mature into fertilizable eggs. Although the effect of gravity on oocyte maturation has been studied to a limited extent, it remains unclear whether oocytes matured under such conditions can sustain full-term development, particularly in animal species other than mice. Consequently, this study examined the impact of SMG on oocyte maturation in mice and cattle.

In this study, the use of a two-axis (3D) clinostat to generate SMG did not impair the efficiency of oocyte maturation (Fig 2A). This contrasts with previous reports showing that SMG generated by a one-axis (2D) clinostat reduces oocyte maturation rates and subsequent embryonic developmental competence [18, 19]. This discrepancy may be attributed to the distinct clinostat systems used to generate SMG. Specifically, a 3D clinostat rotates around two independent axes, facilitating multidirectional dispersion of the gravity vector. Conversely, a 2D clinostat simulates microgravity by rotating samples around a single horizontal axis, resulting in a less comprehensive dispersion of the gravity vector than that of the 3D clinostat [29, 30]. Additionally, 2D clinorotation can induce complex fluid motion within the culture vessel [31], potentially creating unintended mechanical stimuli that affect the samples. Such system-dependent mechanical stress may disrupt cytoskeletal organization and meiotic progression in oocytes. Consequently, the impaired oocyte maturation observed in previous 2D clinostat studies reflects not only the effects of SMG but also additional mechanical stresses inherent to the culture system. Although 3D clinostat systems can mitigate these physical stimuli, they cannot completely eliminate them. To isolate the effects of microgravity more accurately, future studies should incorporate both a 1G control and an additional control group subjected solely to flow– or perfusion-related mechanical stimulation. Furthermore, conducting IVM experiments under actual spaceflight conditions and comparing the outcomes with those obtained under ground-based SMG models will be crucial for validating the findings obtained under SMG.

In mice, SMG-matured oocytes exhibited a higher fertilization rate following IVF compared to 1G-matured oocytes (Fig 3B). While multiple factors may contribute to this difference, one plausible explanation is the enlarged PVS observed in SMG-matured oocytes (Fig 2D). Previous studies have associated PVS formation and size with oocyte quality, meiotic competence, and fertilization-related processes [32, 33]. However, the relationship between PVS size and fertilization outcome remains controversial, as an enlarged PVS does not consistently correlate with improved fertilization [34]. Therefore, the enlarged PVS observed under SMG may indicate altered oocyte morphology and/or changes in oocyte-zona pellucida interactions linked to fertilization competence rather than directly causing an increased fertilization rate. Notably, a key finding of this study was that fertilized oocytes retained the ability to produce viable offspring (Fig 4F). To our knowledge, this is the first study to demonstrate that oocytes matured *in vitro* under SMG can produce live progeny.

In this study, bovine ovaries were used as non-mouse mammalian models. We demonstrated that bovine oocytes could mature under SMG conditions and acquire developmental competence following IVM (Fig 5B). This novel finding establishes the potential to obtain fertilizable oocytes under SMG conditions in mammalian species beyond mice. Although the capacity of bovine oocytes matured under SMG conditions to develop into live offspring was not evaluated, both cleavage and blastocyst formation rates tended to be higher in the SMG group than in the 1G control group, although neither difference was statistically significant (Fig 5B). Bovine blastocysts derived from fertilized oocytes under SMG also exhibited a trend toward reduced cell numbers, consistent with the findings in mice and previous studies culturing fertilized embryos to the blastocyst stage under SMG and actual spaceflight conditions [17, 35, 36]. However, since these studies, including the present study, successfully obtained offspring post-embryo transfer [17, 36], the reduced blastocyst size observed under microgravity does not necessarily reflect compromised embryonic quality. Future investigations should explore the mechanisms driving blastocyst size reduction under microgravity, with a particular focus on cell proliferation, apoptosis, and ICM/TE lineage allocation.

Collectively, the present study demonstrates that mature oocytes with full-term developmental competence can be obtained under SMG conditions generated by a 3D clinostat. To our knowledge, this is the first report showing that mammalian oocytes matured *in vitro* under SMG conditions can result in live offspring, providing crucial evidence of mammalian reproductive potential in space-like environments. These findings support the feasibility of conducting future IVM experiments under actual spaceflight conditions. While it is not definitively established whether the increased fertilization rate observed in the SMG group (Fig 3B) is directly attributable to SMG, similar outcomes in bovine oocytes imply that 3D clinostat-based IVM has potential applications not only for space reproductive studies but also for livestock production on Earth.

## Data availability

All data supporting this study are included in the article and its online supplementary materials.

## Acknowledgements

This research was supported by the Japan Aerospace Exploration Agency (JAXA) under the Flagship Mission, Effects of the Space Environment on Mouse Reproduction Across Generations. We thank all the members of our laboratory for their assistance and insightful discussions. We acknowledge the technical assistance provided by the Advanced Biotechnology Center, Yamanashi University.

This study was supported in part by KAKENHI Grants-in-Aid from the Ministry of Education, Culture, Sports, Science and Technology (MEXT), Japan (Nos. 23K23797, 23K18137, 24H02040 and 26H01049 to G.N.; Nos 25KJ0151 and 26K18225 to T.K.); by the Mochida Memorial Foundation for Medical and Pharmaceutical Research, the Astellas Foundation for Research on Metabolic Disorders, the Naito Foundation, and the Takeda Science Foundation (G.N.); by the Japan Science and Technology Agency (JST) Precursory Research for Embryonic Science and Technology, Grant Number JPMJPR2286 and Core Research for Evolutional Science and Technology, Grant Number JPMJCR26XC (G.N.); and by the Japan Society for the Promotion of Science (JSPS) Research Fellowships for Young Scientists (PD) (T.K.).

## Author contributions

T.K. and G.N. conceived and designed the study. T.K. performed most experiments, analyzed the data, and interpreted the results. T.K. and G.N. prepared the figures and wrote the manuscript.

